# Non-Muscle Myosin 2 is required for INF2-actin mediated regulation of ER-Mitochondrial contacts and mitochondrial division

**DOI:** 10.64898/2026.12.17.774878

**Authors:** Amrapali Ghosh, Brandon Tabori, Maite R. Zavala, Jordan R. Beach, Rajarshi Chakrabarti

**Author notes:** Both authors contributed equally (Amrapali Ghosh, Brandon Tabori). Corresponding author: RC, Department of Pathology and Genomic Medicine, Thomas Jefferson University, 1020 Locust Street, JAH 527G, Philadelphia, PA-19107, US.

## Abstract

INF2-mediated actin filaments play an imperative role in mitochondrial division promoting ER-Mitochondrial contact, ER to Mitochondrial calcium transport and Drp1 recruitment. The precise mechanism of how the linear actin filaments transform into a contractile linker to promote ER-Mitochondrial contact remains elusive. In the present study we demonstrate that non-muscle Myosin 2A is required to transform INF2-mediated actin filaments from steric spacers to linkers promoting ER-Mitochondrial contact. Chemical inhibition and genetic depletion of non-muscle Myosin 2A significantly decreases ER-Mitochondrial contacts. Agonist stimulated INF2-dependent actin filaments significantly disrupt ER-Mitochondrial contacts in the absence of non-muscle Myosin 2A. Moreover, our work shows that in addition to incorporation into the actin meshwork, non-muscle Myosin 2A is recruited close to mitochondria and physically interacts with molecules at outer mitochondrial membrane. Generation of actin polarity for non-muscle myosin activity is independent of Spire1 and solely dependent on INF2. Spire1 depletion regulates mitochondrial division through regulation of Drp1 recruitment. Finally, expressing constitutive linkers to promote ER-Mitochondrial contacts completely restored ER-Mitochondrial calcium transfer, Drp1 recruitment and mitochondrial division in non-muscle Myosin 2A depleted cells.

**Summary Statement:** non-muscle Myosin 2 transforms INF2-polymerized actin filaments into a contractile linker to promote ER-Mitochondrial contact regulating ER to Mitochondrial calcium transfer and mitochondrial division.

## Introduction

Mitochondria are highly dynamic organelles that continuously undergo fission and fusion to maintain mitochondrial morphology, distribution, and function. The balance between these different processes is essential for several aspects of cellular physiology, including energy metabolism, calcium homeostasis, mitochondrial quality control, apoptosis, and cellular adaptation to stress ^1^. Mitochondrial division is particularly important for maintaining mitochondrial homeostasis, facilitating the segregation of damaged mitochondrial components, and regulating mitochondrial inheritance during cell division ^2^. Consequently, defects in mitochondrial dynamics have been associated with several pathological conditions, including neurodegenerative diseases, cardiovascular disorders, and metabolic dysfunction ^3^.

Mitochondrial division is a multistep process involving the initial constriction of the mitochondrial membranes, followed by membrane scission. The dynamin-related GTPase DRP1 (dynamin-related protein 1) is the principal molecular machinery responsible for the final stage of mitochondrial division. DRP1 is recruited from the cytosol to the outer mitochondrial membrane (OMM), where it assembles into higher-order oligomeric structures that constrict the mitochondrial tubule through GTP hydrolysis. DRP1 recruitment is facilitated by several outer mitochondrial membrane-associated adaptor proteins, including mitochondrial fission factor (MFF), mitochondrial dynamics proteins of 49 and 51 kDa (MiD49 and MiD51), and Fis1 ^4^. However, mitochondria are considerably wider than the constriction diameter that DRP1 oligomers can efficiently accommodate, suggesting that additional mechanisms are required to initiate mitochondrial pre-constriction before DRP1-mediated membrane scission ^5^.

Increasing evidence identifies the actin cytoskeleton as a critical regulator of mitochondrial division, both during the initial mitochondrial pre-constriction process ^6^ and in the terminal stages of OMM division ^7^ Early studies demonstrated that actin dynamics regulate DRP1-dependent mitochondrial fission, establishing an important connection between the cytoskeleton and mitochondrial dynamics ^8^. Subsequently, the endoplasmic reticulum (ER)-associated formin protein inverted formin 2 (INF2) was identified as an important regulator of mitochondrial fission through its ability to nucleate and polymerize actin filaments at ER–mitochondria contact sites ^9^. INF2-mediated actin polymerization promotes close contacts between ER and Mitochondria (ERMCS) ^6^ and facilitates both IP3R-mediated ER calcium release ^10^ and mitochondrial calcium uptake ^6,10^. This increase in matrix calcium stimulates mitochondrial constriction and division of the inner mitochondrial membrane (IMM) ^6^. On a slightly slower timescale, INF2-mediated actin filaments also facilitates DRP1 recruitment to mitochondrial fission sites leading to division of the outer mitochondrial membrane (OMM) ^11,12^. While additional regulatory factors like Spire1 ^13^, Myo19 ^14^, trans-Golgi-derived vesicles (TGN) ^15^, lysosomes ^16^, formin nucleator FMNL1 ^7^ play critical role(s) in the process of mitochondrial division, the precise mechanism by which actin filaments regulate the proximity of the two membranes (ER and mitochondria) remains elusive.

Another important component of the cytoskeletal machinery involved in mitochondrial division is non-muscle myosin 2 (NM2), an actin-based molecular motor that converts ATP hydrolysis into mechanical force. NM2 exists as three major isoforms in mammalian cells: NM2A, NM2B, and NM2C, encoded by MYH9, MYH10, and MYH14, respectively that have been extensively studied in the context of cell migration (Beach et al., 2014; Beach et al., 2017; Vicente-Manzanares et al., 2007) and cortical actin dynamics ^17,18^. Through the formation of bipolar filaments, NM2 generates contractile forces by interacting with actin filaments of opposing polarity. This actomyosin contractility is essential for numerous cellular processes, including cell migration, cytokinesis, intracellular organization, and maintenance of cellular architecture. Given its ability to generate mechanical forces within actin networks, NM2 represents a speculative but unproven mechanism for generating the mechanical forces required for mitochondrial constriction and division. Pharmacological inhibition of NM2 using blebbastatin, as well as depletion of NM2A, NM2B or NM2C ^6,19–21^, was shown to result in increased mitochondrial length. Furthermore, active NM2 accumulates in punctate structures associated with mitochondria in an INF2- and actin-dependent manner ^20^. Importantly, inhibition of NM2 also reduced DRP1 association with mitochondria, suggesting that NM2 activity contributes not only to mitochondrial constriction but also to the efficient recruitment of the mitochondrial fission machinery ^20,21^. Additionally using platinum replica electron microscopy, it was demonstrated that NM2 are embedded within an interstitial actin network consisting predominantly of long, unbranched actin filaments. This revealed that mitochondrial constriction sites are frequently associated with intersecting actin filaments, whereas NM2 is present in the surrounding cytoskeletal network rather than being specifically enriched at constriction sites ^22^. Recent evidences further suggested that NM2 might shape organization of INF2-mediated actin network and facilitate ER to mitochondrial calcium transport, IMM constriction and division ^20^. These findings establish a connection between actomyosin activity, calcium signaling, and the regulation of mitochondrial division. Despite these advances, the precise mechanisms through which NM2 regulates mitochondrial calcium uptake, Drp1 recruitment and mitochondrial division remain incompletely understood. In particular, how INF2-mediated actin filament organization contribute to the generation and spatial regulation of mechanical forces to promote ERMC needs to be elucidated.

In this present study we unravel both these areas and mechanistically demonstrate that (1) NM2 transforms actin filaments from spacers to linkers of ERMC and (2) NM2 induced effects of mitochondrial division proceeds solely through mediation of ERMC. Briefly, we show that inhibition/depletion of NM2 significantly decreases ERMC both in stimulated and unstimulated conditions. This decrease in ERMC is consequent upon INF2-mediated actin filaments failing to become a linker in the absence of NM2. We further demonstrate that NM2 physically interacts with OMM in an INF2-mediated actin dependent manner to perform its role in ERMC generation. The actin polarity is exclusively generated by INF2 and does not require participation from Spire1. Infact spire1 depletion does not alter extent of ERMC or ER to mitochondrial calcium transport but influences Drp1 recruitment to inhibit mitochondrial division. Finally restoring ERMC through expression of synthetic linkers rescued Drp1 recruitment and mitochondrial division in NM2 depleted/inhibited cells suggesting that NM2 specifically regulates actin-mediated ERMC to promote mitochondrial division.

## Results

### NM2 regulates ER-Mitochondrial contacts

To investigate the role of NM2 in regulation of ERMC, we first performed Proximity Ligation Assay (PLA) using calnexin (ER) and Tom20 (mitochondria) antibodies as surrogates for ER-Mitochondrial proximity in HeLa cells following either acute blebbastatin (Blebb) treatment or siRNA mediated depletion of NM2A (**Fig S1A**). Density of PLA signal revealed a mild but significant decrease in overall proximity of ER and mitochondrial membranes upon inhibition and depletion of NM2A (***Fig 1A, B***). As calnexin and Tom20 are general membrane markers for their respective organelles, we next evaluated proximity of an established ERMC pair IP3R and VDAC. The density of PLA signal for IP3R-VDAC was significantly reduced upon both Blebb-mediated NM2 inhibition or siRNA mediated NM2A depletion (***Fig 1C, D***). The extent of reduction in IP3R-VDAC proximity was significantly more than that observed for Calnexin-Tom20 suggesting that inhibition of NM2A might have a significant effect on interaction of proteins involved in ERMC. Further we carried out quantitative evaluation of ERMC using thin-section TEM of HeLa cells following either Blebb treatment or siRNA mediated depletion of NM2A. Both NM2A inhibition and depletion significantly reduced the functionally relevant close contacts (0-40 nm) between ER and mitochondria (***Fig 1E-F***) and increased the minimum distance between them (***Fig 1G***). Finer evaluation of these close contacts revealed that NM2A inhibition/depletion significantly decreased both the tightest contacts (0-10, 10-20 nm) and the less tight ones (20-30, 30-40 nm) (***Fig 1H***) suggesting that acute depletion of NM2A significantly alters the extent of ERMC in unstimulated cells. We further wanted to evaluate the status of candidate ERMC tether molecules upon inhibition of NM2A. Western blot analysis revealed subtle change in abundance of candidate ERMC molecules mainly upon depletion of NM2A (***Fig S1A***). The abundance of VAPB, PERK and Mfn2 was slightly reduced upon NM2A depletion but not Blebb induced inhibition (***Fig S1A***). However, the relative abundance of PTPIP51, ATAD3, IP3R, VDAC1 and INF2 remain unchanged upon depletion or inhibition of NM2A (***Fig S1A***). Therefore, the mechanism of reduction in ERMC is unlikely via NM2-mediated alternations of genetic programs.

**Figure 1:**
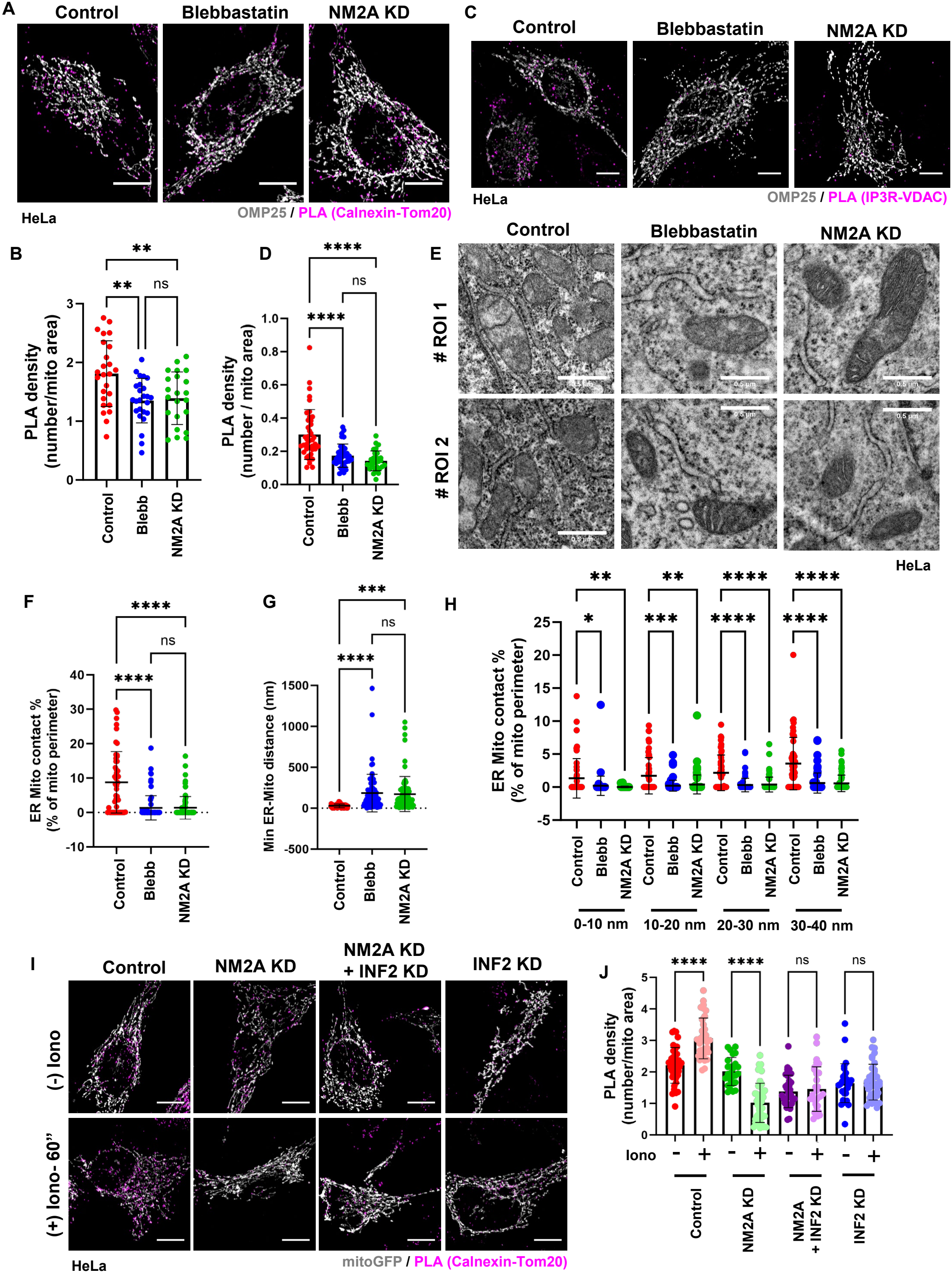
Acute inhibition/depletion of NM2A decreased actin-mediated ER-Mito contacts. A. Representative fixed-cell images from Proximity Ligation Assay (PLA) against Calnexin (ER) and Tom20 (Mitochondria) (PLA dots in magenta) in HeLa cells either treated with 50 µM Blebbastatin for 1 hour or knocked down for NM2A. mCherry-OMP25 marking mitochondria shown in gray. Scale: 10µm. B. Quantification of PLA density expressed as number of dots per mitochondria area. Data from 25 (Control), 25 (Blebbastatin) and 22 (NM2A KD) cells from 3 independent experiment. Graph shows Mean ± S.D. One-way Anova used. ** p=0.0027 (Ctrl Vs Blebb) and p=0.0093 (Ctrl Vs NM2A KD). C: Representative fixed-cell images from Proximity Ligation Assay (PLA) against pan-IP3R (ER) and VDAC1 (Mitochondria) (PLA dots in magenta) in a HeLa cells either treated with 50 µM Blebbastatin for 1 hour or knocked down for NM2A. mCherry-OMP25 marking mitochondria shown in gray. Scale: 10µm. D. Quantification of PLA density expressed as number of dots per mitochondria area. Data from 41 (Control), 36 (Blebbastatin) and 29 (NM2A KD) cells from 3 independent experiment. Graph shows Mean ± S.D. One-way Anova used. **** p<0.0001 E. Representative images from thin-section TEM in HeLa Control, Blebbastatin treated and NM2A KD cells showing ER and mitochondria in the sections. The arrows represent close contact between ER and Mitochondria in the sections. Scale: 500 nm. F. Scatter plots showing the percentage of close ER-Mito contacts, expressed as % of mitochondrial perimeter having an ER between 0-40 nm. Data of 48 (Control), 75 (Blebbastatin) and 75 (NM2A KD) mitochondria, from 3 independent experiments. Graphs show Mean ± S.D. One-way Anova used. **** p<0.0001 G. Scatter plot showing the minimum distance between a mitochondrion and an ER from TEM images. Data of 48 (Control) & 75 (Blebbastatin) and 75 (NM2A KD) mitochondria, from 3 independent experiments. Graphs show Mean ± S.D. One-way Anova used. **** p<0.0001 (Ctrl Vs Blebb) and *** p=0.0002 (Ctrl Vs NM2A KD) H. Scatter plots showing the percentage of close ER-Mito contacts, expressed as % of mitochondrial perimeter having an ER between 0-10, 10-20, 20-30, and 30-40 nm. Data of 48 (Control), 75 (Blebbastatin) and 75 (NM2A KD) mitochondria, from 3 independent experiments. Graphs show Mean ± S.D. One-way Anova used. * p=0.0494 (0-10nm; Ctrl/Blebb), ** p=0.0079 (0-10 nm; Ctrl/NM2A KD), *** p=0.0008 (10-20nm; Ctrl/Blebb), ** p=0.0072 (10-20 nm; Ctrl/NM2A KD), **** p<0.0001 (for all others). I. Representative fixed-cell images from Proximity Ligation Assay (PLA) against Calnexin (ER) and Tom20 (Mitochondria) (PLA dots in magenta) in HeLa control, NM2A KD, NM2A-INF2 KD and INF2 KD cells before and after 60 seconds of Ionomycin treatment (4µM). mCherry-OMP25 marking mitochondria shown in gray. Scale: 10µm. J. Quantification of PLA density expressed as number of dots per mitochondria area. Data from 39 (Control), 35 (Control + Iono), 25 (NM2A KD), 46 (NM2A KD + Iono), 34 (NM2A-INF2 KD), 29 (NM2A-INF2 KD + Iono), 29 (INF2 KD) and 38 (INF2 KD + Iono) cells from 3 independent experiment. Graph shows Mean ± S.D. One-way Anova used. **** p<0.0001

Next we wanted to test whether NM2A is required to increase ERMC during calcium-induced global generation of INF2-mediated actin filaments at the ER-Mitochondrial interface. To this end we treated control and NM2A KD HeLa cells with ionomycin for 60 seconds and evaluated calnexin-Tom20 PLA density. 60 seconds of ionomycin stimulation generates actin assembly (**Fig S1B, C**) and concurrently we observed a significant increase in PLA density in the control cells (***Fig 1I, J***). Interestingly, NM2A KD cells under similar stimulation did not show this increase in PLA density and in fact quite paradoxically showed a further reduction of the PLA density compared to the untreated NM2A KD cells (***Fig 1I, J***). Surprisingly ionomycin-induced actin assembly in NM2A KD cells was significantly stronger compared to the control cells (**Fig S1B-D**). We wondered whether the INF2-generated actin filaments in the absence of NM2A started operating as steric spacers for ER-Mitochondrial membranes. To test this, we evaluated Calnexin-Tom20 PLA density in HeLa cells depleted for both INF2 and NM2A (**Fig S1D**) before and after ionomycin treatment. These double KD cells neither showed an induction of actin assembly following ionomycin treatment (**Fig S1B-D**) nor a further reduction of ionomycin-induced reduction of ER-Mitochondrial proximity as observed in NM2A KD cells (***Fig 1I, J***). The phenotype observed was similar to that observed for INF2 KD alone (***Fig 1I, J*; S1B-D**). These results show that acute depletion of NM2 significantly reduced ERMC; furthermore, induction of INF2-mediated actin filaments failed to induce ERMC in the absence of NM2.

Next we wanted to evaluate the status of ERMC upon chronic depletion of NM2A. We performed PLA in a previously characterized MEF-NM2A-KO cell line ^23^ (***Fig S2A***). Since these MEF cells appeared significantly resistant to exogenous gene expression, the PLA abundance were normalized to cell area instead of mitochondrial area. The overall ratio of cellular area to mitochondrial area was comparable in MEF-WT and NM2A KO cells (***Fig S2B, 2C***). Similar to results obtained in the HeLa cells, NM2A-KO cells also showed a slight but significant decrease in Calnexin-Tom20 PLA density but a significantly greater reduction in IP3R-VDAC PLA density (***Fig 2A-D***). Evaluation of thin-section TEM images from these cells revealed a significant reduction in close contacts (0-40 nm) (***Fig 2E, F*)** and a concurrent increase in the minimum distance between ER and mitochondria (***Fig 2G***) in MEF-NM2A-KO cells compared to the wild type MEF cells. However further dissection of the close contacts revealed that unlike acute depletion in HeLa cells, NM2A-KO cells displayed significant preservation of the tightest contacts between ER and mitochondria (0-10, 10-20 nm) while significant reduction of only the less tight contacts between the organelles (20-30, 30-40 nm) (***Fig 2H***). We also evaluated the abundance of candidate ERMC proteins upon chronic depletion of NM2A (***Fig S2A***). Compared to acute knockdown in HeLa cells, the abundance of INF2 and PERK was contrastingly elevated in MEF-NM2A-KO cells (***Fig S2A***), suggesting a probable activation of a compensation regime in these cells. The relative abundance of other members tested was similar in both WT and NM2A KO cells (***Fig S2A***). Ionomycin treatment induced actin assembly in the WT cells (**Fig S2D**) which also showed a significant increase in PLA (Calnexin-Tom20) density (***Fig 2I, J***). This increase in ERMC was completely subdued upon simultaneous treatment with actin polymerization inhibitor latrunculin A (latA) (***Fig 2I, J***). While NM2A KO cells still retained ionomycin-induced actin assembly (**Fig S2D**), the PLA density measuring extent of ERMC was significantly reduced compared to untreated NM2A-KO cells (***Fig 2I, J***). Simultaneous latA treatment inhibited the ionomycin-induced reduction of ERMC in the NM2A KO cells (***Fig 2I, J***). Overall, these results suggest than NM2 is important for ERMC generation in HeLa cells and MEF cells. While INF2-mediated actin filaments, in the presence of NM2, function as a linker promoting ERMC, the same actin filaments transform into a spacer decreasing ERMC in the absence of NM2.

**Figure 2:**
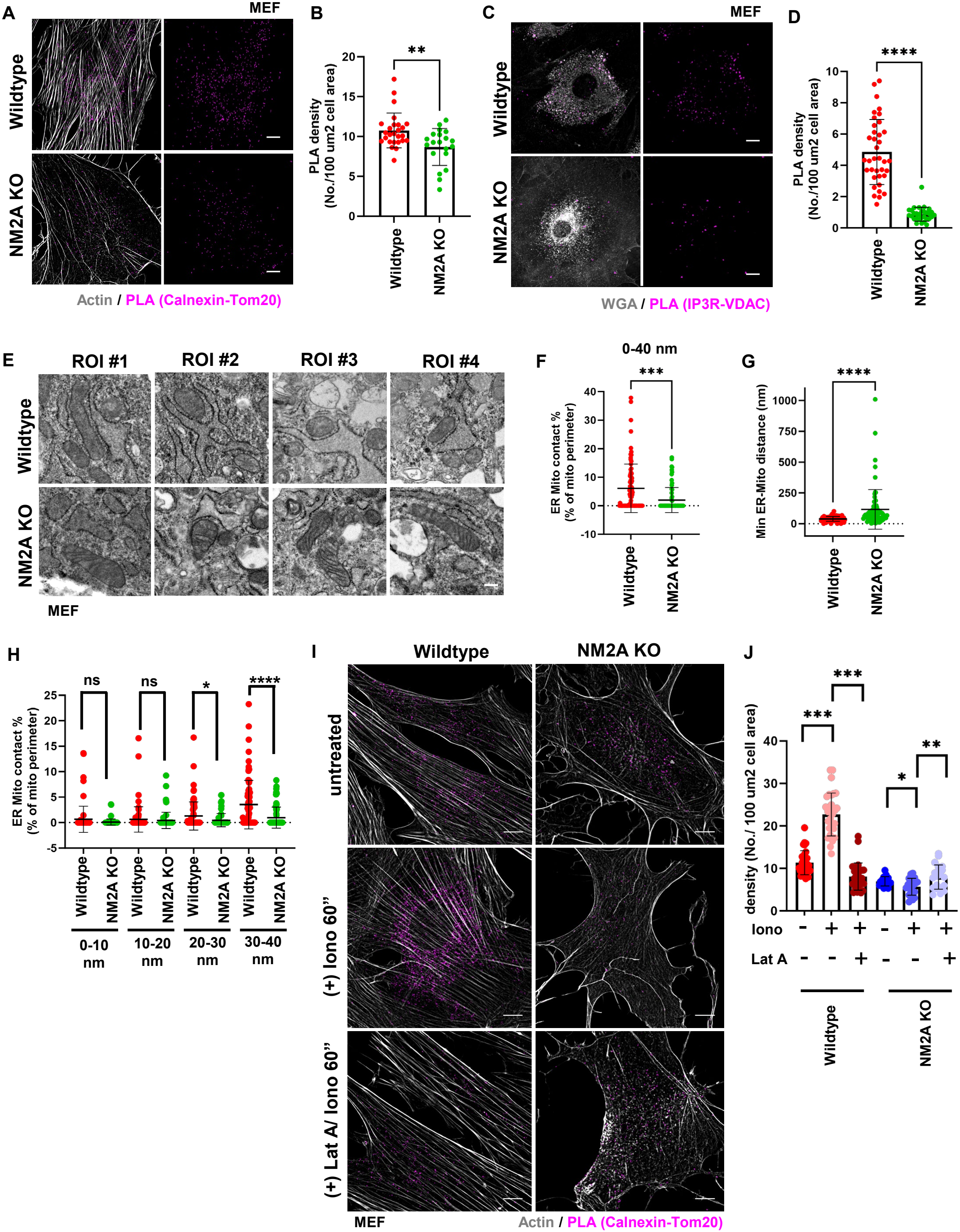
Chronic depletion of NM2A decreases actin-mediated ER-Mito contacts. A. Representative fixed-cell images from Proximity Ligation Assay (PLA) against Calnexin (ER) and Tom20 (Mitochondria) (PLA dots in magenta) in WT and NM2A-KO MEF cells. Rhodamine phalloidin marking actin filaments is shown in gray. Scale: 10µm. B. Quantification of PLA density expressed as number of dots per cellular area. Data from 26 (WT) and 20 (NM2A KO) cells from 3 independent experiment. Graph shows Mean ± S.D. Unpaired t-test used with Welch’s correlation. ** p=0.0034 C: Representative fixed-cell images from Proximity Ligation Assay (PLA) against pan-IP3R (ER) and VDAC1 (Mitochondria) (PLA dots in magenta) in WT and NM2A-KO MEF cells. WGA making overall cell boundary is shown in gray. Scale: 10µm. D. Quantification of PLA density expressed as number of dots per cellular area. Data from 37 (WT) and 30 (NM2A KO) cells from 3 independent experiment. Graph shows Mean ± S.D. Unpaired t-test used with Welch’s correlation. **** p<0.0001 E. Representative images (4 ROI from 4 independent images) from thin-section TEM WT and NM2A-KO MEF cells showing ER and mitochondria in the sections. The arrows represent close contact between ER and Mitochondria in the sections. Scale: 200 nm. F. Scatter plots showing the percentage of close ER-Mito contacts, expressed as % of mitochondrial perimeter having an ER between 0-40 nm. Data of 79 (WT) and 72 (NM2A KO) mitochondria, from 3 independent experiments. Graphs show Mean ± S.D. Unpaired t-test used with Welch’s correlation. **** p<0.0001 G. Scatter plot showing the minimum distance between a mitochondrion and an ER from TEM images. Data of 79 (WT) and 72 (NM2A KO) mitochondria, from 3 independent experiments. Graphs show Mean ± S.D. Unpaired t-test used with Welch’s correlation. *** p<0.0001 H. Scatter plots showing the percentage of close ER-Mito contacts, expressed as % of mitochondrial perimeter having an ER between 0-10, 10-20, 20-30, and 30-40 nm. Data of 79 (WT) and 72 (NM2A KO) mitochondria, from 3 independent experiments. Graphs show Mean ± S.D. Unpaired t-test used with Welch’s correlation. * p=0.0212 (20-30nm), **** p<0.0001 (30nm-40nm). I. Representative fixed-cell images from Proximity Ligation Assay (PLA) against Calnexin (ER) and Tom20 (Mitochondria) (PLA dots in magenta) in WT and NM2A-KO MEF cells before and after 60 seconds of Ionomycin treatment (4µM) in the presence or absence of Latrunculin A (500nM). Rhodamine phalloidin marking actin filaments is shown in gray. Scale: 10µm. J. Quantification of PLA density expressed as number of dots per cellular area. Data from 32 (WT-DMSO), 31 (WT + Iono), 28 (WT + LatA/Iono), 19 (NM2A KO + DMSO), 21 (NM2A-KO + Iono) and 20 (NM2A-KO + LatA/Iono). Graph shows Mean ± S.D. Unpaired t-test used. *** p<0.0001 (WT-DMSO/ WT-Iono and WT-Iono/WT-LatA-Iono), * p=0.0188 (NMIIA KO/ NMIIA KO-Iono), ** p=0.0052 (NMIIA KO-Iono / NMIIA KO-LatA-Iono)

### NM2A is recruited at the vicinity of mitochondria to induce ERMC

While NM2 isoforms including NM2A was shown to be enriched on ionomycin-induced INF2-mediated actin filaments ^20^, we wanted to further decipher its position with respect to mitochondria. Through immunofluorescent imaging of HeLa cells expressing the OMM marker OMP25, we detected partial colocalization of endogenous NM2A with the mitochondria (OMP25) under unstimulated conditions (***Fig 3A, B***). Ionomycin stimulation that induces INF2-mediated actin assembly (**Fig S1B, C**) also significantly increased NMIIA-OMP25 co-localization (***Fig 3A, B***) compared to untreated cells. LatA treatment or depletion of INF2 blocked the ionomycin-induced actin assembly (**Fig S1B-D**) and significantly reduced this recruitment of NM2A on mitochondria (***Fig 3A, B***) suggesting an INF2-actin mediated recruitment of NM2A to OMM. Ionomycin treatment also induces phosphorylation of MRLC at a similar kinetics to that of the actin assembly ^20^. Immunofluorescent imaging of p-MRLC also revealed a similar pattern as observed for NM2A, where ionomycin treatment induced an increase in p-MRLC colocalization with OMP25 in an INF2 and actin dependent manner (***Fig 3C, D***).

**Figure 3:**
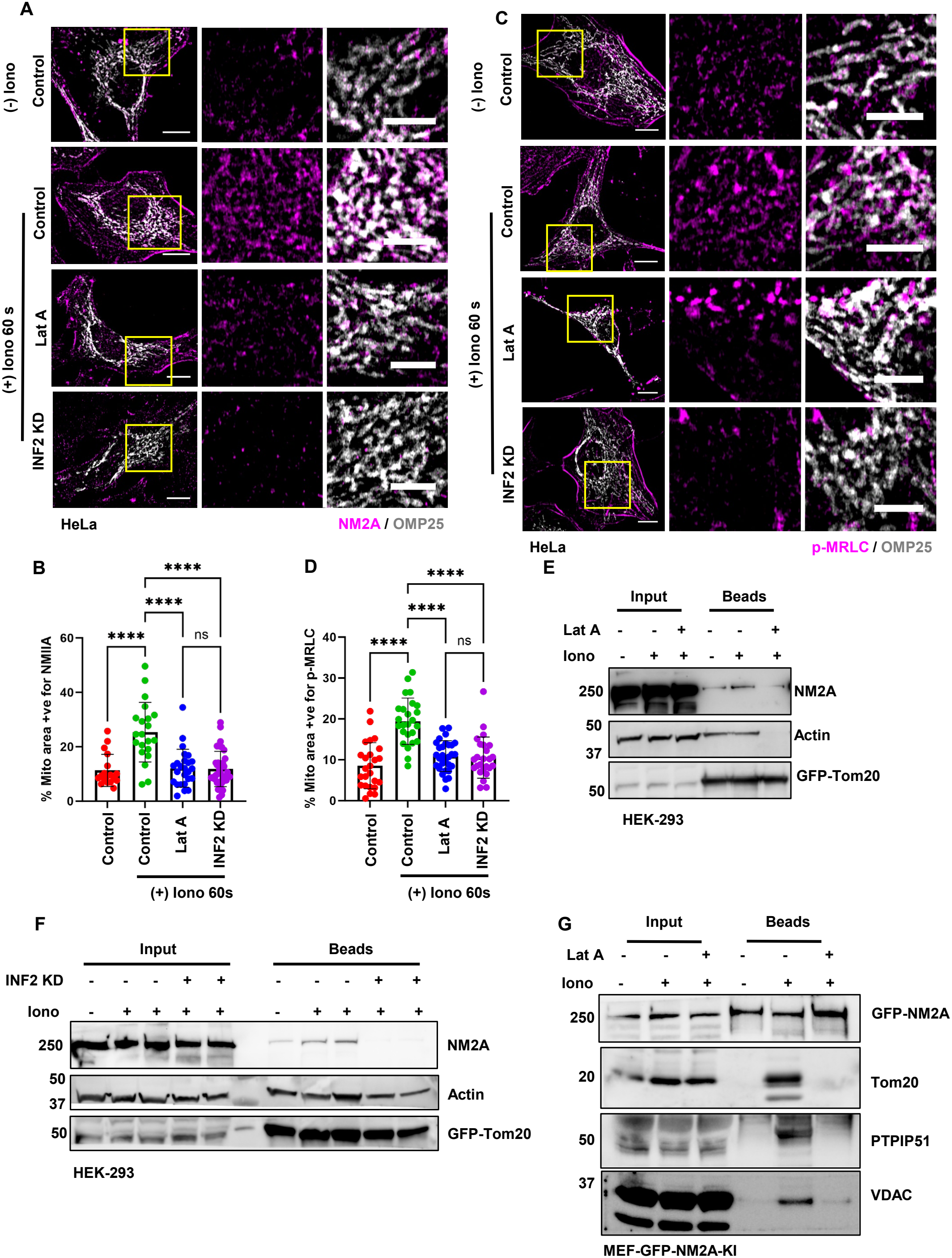
INF2-Actin mediated recruitment of NM2A to mitochondria. A: Representative fixed-cell HeLa cell (Control and INF2 KD) images expressing mCherry-OMP25 and stained for NMIIA (magenta) following respective treatments as marked. Scale: 10µm. B: Quantification showing % mitochondrial area positive for NMIIA from images shown in Fig 3A. Data from 18 (Control), 21 (Control + Iono), 25 (Control + Lat A-Iono) and 36 (INF2 KD + Iono) cells from 3 independent experiments. Graph shows mean ± S.D. One-way Anova used. **** p<0.0001. C: Representative fixed-cell HeLa cell (Control and INF2 KD) images expressing mCherry-OMP25 and stained for p-MRLC (magenta) following respective treatments as marked. Scale: 10µm. D: Quantification showing % mitochondrial area positive for NM2A from images shown in Fig 3C. Data from 25 (Control), 25 (Control + Iono), 29 (Control + Lat A-Iono) and 25 (INF2 KD + Iono) cells from 3 independent experiments. Graph shows mean ± S.D. One-way Anova used. **** p<0.0001. E: Western blot analysis following GFP-trap pull down from HEK-293 cells expressing Tom20-GFP following ionomycin (4 µM/60s) and ionomycin + Lat A (500 nM) treatments showing NM2A, Actin and Tom20-GFP. F: Western blot analysis following GFP-trap pull down from HEK-293 cells (control and INF2 KD) expressing Tom20-GFP following ionomycin (4 µM/60s) treatment showing NM2A, Actin and Tom20-GFP. G: Western blot analysis following GFP-trap pull down from MEF-GFP-NM2A-KI cells expressing following ionomycin (4 µM/60s) and ionomycin + Lat A (500 nM) treatments showing GFP-NMIIA, Tom20, PTPIP51 and VDAC1.

While immunofluorescence imaging suggest an increase in NM2A proximity with mitochondria, it does not confirm a physical interaction between OMM and NM2A. To further examine this, we carried out GFP-trap pull down assay from HEK-293 cells expressing GFP-Tom20 and evaluated the eluates for the presence of NM2A. We detected little NM2A in the GFP-trap immunoprecipitated eluates suggesting that a pool of NM2A might associate with mitochondria under unstimulated conditions (***Fig 3E, F***). Ionomycin stimulation increased the relative abundance of NM2A in these eluates (***Fig 3E, F***). Both latA treatment (***Fig 3E***) and INF2 depletion (***Fig 3F***) significantly blunted the ionomycin-induced increase of NM2A in the pull-down eluates. Furthermore, we also immunoprecipitated GFP-NM2A from previously characterized GFP-NM2A knock-in MEF cell line ^23^ using GFP-trap and evaluated the presence of candidate OMM proteins. We detected endogenous VDAC, Tom20 and PTPIP51 only in the ionomycin-induced samples with little to no detection in either the control or latrunculin-treated ionomycin induced samples (***Fig 3G***). Overall, these results confirm that in addition to enrichment with the ionomycin-induced INF2-mediated actin filaments, NM2A is physically recruited to OMM to mediate its role in ERMC generation.

### NM2-INF2 mediated ERMC is independent of Spire1

Since NM2 at the stress fibers have been shown to bind and contract polar actin bundles ^24,25^, we wondered how anti-parallel actin filaments originate at the ER-Mitochondrial interface. We thought of following two possibilities: (1) INF2-generated actin filaments from the wrapped ER could generate the requisite anti-parallel filaments for NM2 to associate and contract (**Fig 4A**) or (2) Mitochondrially localized spliced variant of Spire1 is required to generate anti-parallel actin filaments in conjunction with INF2 (**Fig 4A**). We tested the second possibility to assess the role of Spire1 ^13^ in mediating ERMC. Total Spire1 depletion in HeLa cells (***Fig S3A***) (which should deplete the spliced variant Spire1c as well) significantly elongated mitochondrial length (***Fig S3B, C***) and decreased mitochondrial fission rates (***Fig S3D***). However, Spire1 depletion did not lead to a decrease in ionomycin-induced actin assembly (***S3A; Fig S1B, C***). We next evaluated abundance of ERMC using Calnxin-Tom20 PLA assays. Spire1 depletion did not have any significant effect on PLA density in the unstimulated HeLa cells (***Fig 4B, C***). Surprisingly ionomycin-stimulation showed a slight but significantly higher ERMC in Spire1 depleted cells compared to the control cells (***Fig 4C, D***). These results suggest that while in unstimulated conditions Spire1 have no effect on ER-Mitochondrial proximity, upon generation of INF2-mediated actin filaments Spire1 has a slight negative effect (if at all) on ER-Mitochondrial proximity. Thus, it seems that Spire1 is not required for ERMC generation both during unstimulated and following ionomycin stimulation.

**Figure 4:**
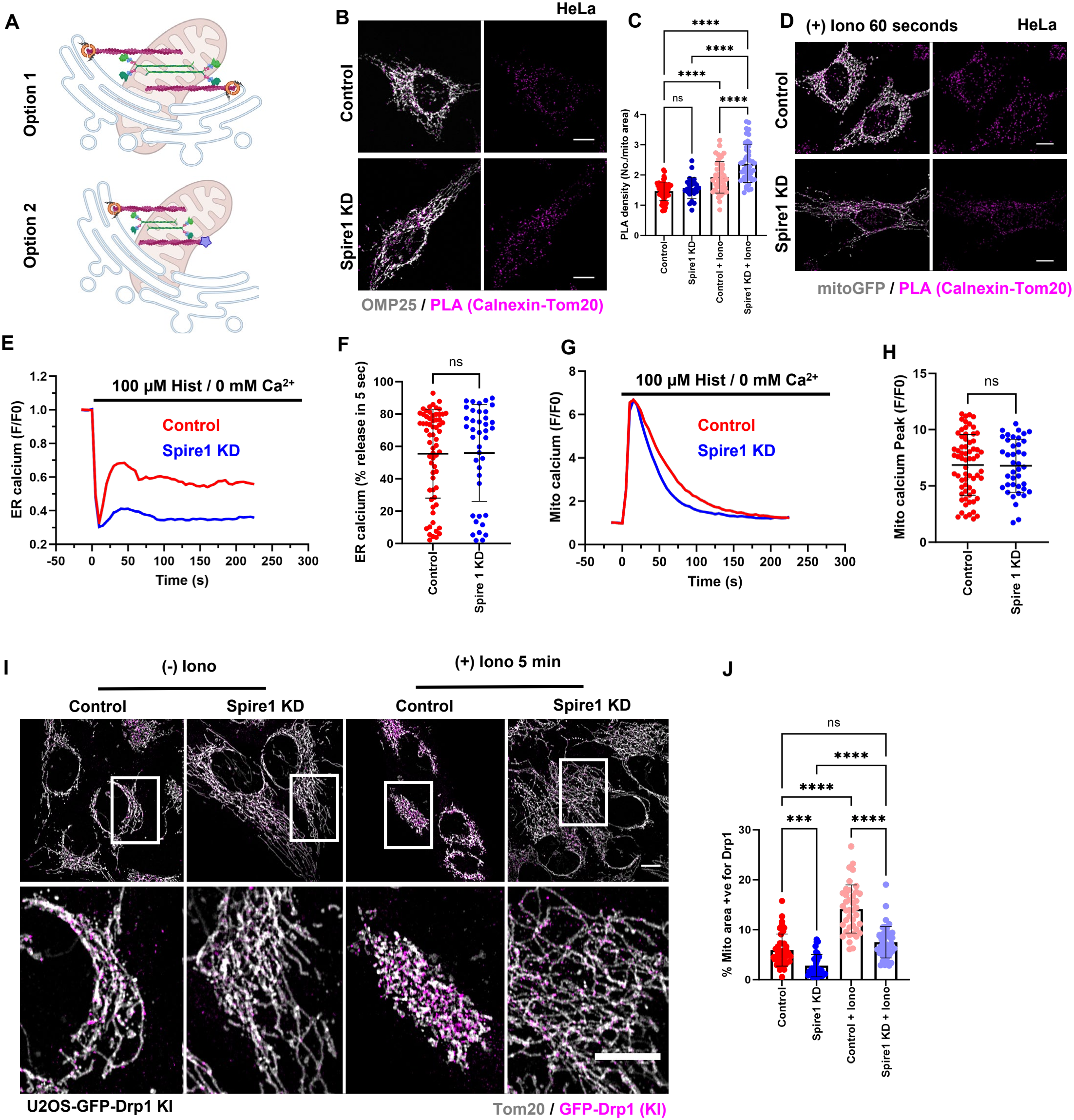
Actin-NM2A mediated ERMC is independent of Spire1. A: Graphical representation of two possible modes of generation of anti-parallel actin filaments either through INF2 alone (option 1) or through a combined effect of INF2 and Spire 1 (option 2). Representation prepared in Bio render. B: Representative fixed-cell images from Proximity Ligation Assay (PLA) against Calnexin (ER) and Tom20 (Mitochondria) (PLA dots in magenta) in control and Spire1 KD HeLa cells. mCherry-OMP25 marking mitochondria shown in gray. Scale: 10µm. C: Quantification of PLA density expressed as number of dots per mitochondrial area. Data from 57 (control), 26 (Spire 1 KD), 43 (Control + Iono) and 48 (Spire1 KD + Iono) HeLa cells from 3 independent experiment. Graph shows Mean ± S.D. One-way Anova used. **** p<0.0001 D: Representative fixed-cell images from Proximity Ligation Assay (PLA) against Calnexin (ER) and Tom20 (Mitochondria) (PLA dots in magenta) in ionomycin (4 uM/ 60s) treated control and Spire1 KD HeLa cells. mitoGFP marking mitochondria shown in gray. Scale: 10µm. E: ER calcium transients measured in control and Spire1 KD HeLa cells transfected with ER calcium sensor ERGCaMP150 (Kd 150 µM) following 100 uM Histamine stimulation in the absence of extracellular calcium. F: Quantification of % decrease in ER calcium in 5 seconds following 100 µM histamine stimulation in control and Spire1 KD HeLa cells. Data from 66 (Control) and 40 (Spire 1 KD) cells from 3 independent experiments. Graph shows mean ± S.D. Unpaired T-test used. G: Mitochondrial calcium transients measured in control and Spire1 KD HeLa cells transfected with Mitochondrial calcium sensor MitoRGeco (Kd 0.5 µM) following 100 uM Histamine stimulation in the absence of extracellular calcium. H: Quantification of max fold change in mitochondrial calcium (F/F0) following 100 uM histamine stimulation normalized to pre-stimulated in control and Spire1 KD HeLa cells. Data from 66 (Control) and 40 (Spire 1 KD) cells from 3 independent experiments. Graph shows mean ± S.D. Unpaired T-test used. I: Representative fixed U2-OS-GFP-Drp1 KI (Control and Spire 1 KD) images showing Tom20 (gray) and GFP-Drp1 (magenta) with or without ionomycin (4 µM/ 5 min) treatment. Scale bar 10 µm. J: Quantification showing % mitochondrial area positive for GFP-Drp1 from images shown in 4I. Data from 41 (control), 37 (Spire 1 KD), 40 (Control + Iono) and 46 (Spire 1 KD + Iono) cells from 3 independent experiments. Graph shows mean ± S.D. One-way Anova used. *** p=0.0007 (Control Vs Spire1 KD), **** p<0.0001 (for all others).

Functionally, the abundance and extent of ERMC is known to affect ER to mitochondrial calcium transfer. We have previously seen that depletion of both INF2 ^6^ and NM2 isoforms ^6,20^ have significantly reduced mitochondrial calcium uptake. We next tested ER and mitochondrial calcium transients in control and Spire1 depleted HeLa cells. Histamine stimulation showed similar kinetics of acute ER calcium release and mitochondrial calcium uptake in both control and Spire1 depleted HeLa cells (***Fig 4E-H***) suggesting that Spire1 depletion does not affect ERMC both structurally and functionally. We next evaluated the relative abundance of Drp1 on mitochondria upon depletion of Spire1 in HeLa cells. The abundance of mitochondrially associated Drp1 was significantly reduced in the Spire1 depleted HeLa cells compared to the control cells. While ionomycin stimulation caused significant increase of mitochondrially associated Drp1 in control cells, such increase in Drp1 abundance on mitochondria in the Spire1 depleted cells was not seen (***Fig S3E, F***). We validated these results using a previously validated U2OS-GFP-Drp1 knock in cell line where one copy of Drp1 has been labelled with GFP ^11^. Similar to results obtained in HeLa cells, depletion of Spire1 in these U2OS cells elongated mitochondria and significantly reduced mitochondrially localized Drp1 (***Fig 4I, J***). While Ionomycin stimulation significantly increased Drp1 on mitochondria in the control cells, depletion of Spire1 significantly stunted this recruitment (***Fig 4I, J***). Overall, these results reveal that (1) Spire1 is dispensable for NM2-INF2 mediated generation of ERMC; (2) Spire1 induced regulation of mitochondrial morphology is independent of ERMC or ER-Mitochondrial calcium transfer; (3) Spire1 mediated control of mitochondrial morphology might be through its regulation of mitochondrial Drp1 recruitment.

### Induction of ERMC using synthetic linkers restores mitochondrial division in NMIIA depleted cells

Depletion of NM2A have been shown to affect mitochondrial calcium uptake, Drp1 recruitment to OMM and mitochondrial division ^6,20,21^. We wanted to investigate whether these events were primarily due to inhibition of ERMC. To test this, we transfected a previously characterized constitutive ER-Mitochondrial tether (ER-RFP-Mito) ^26,27^ into HeLa cells, treated them with blebbastatin and evaluated histamine-induced mitochondrial calcium transients (***Fig 5A-C***). Blebbastatin-induced inhibition of NM2 activity significantly reduced histamine induced mitochondrial calcium uptake which was substantially rescued in ER-RFP-Mito expressing HeLa cells **(*Fig 5A-C*)**. Control cells expressing the synthetic tether also displayed an increase in mitochondrial calcium uptake compared to untransfected control cells (***Fig 5A-C***). Next we depleted NM2A and overexpressed ER-RFP-Mito for 16 hours prior to histamine stimulation. Similar to Blebbastatin treated cells, NM2A depleted cells also showed marked decrease in histamine-induced mitochondrial calcium uptake which was significantly recovered in ER-RFP-Mito expressing NM2A depleted cells (***Fig 5A-C***). Next we evaluated Drp1 recruitment onto mitochondria in control and blebbastatin treated HeLa cells. Similar to previous reports ^20,21^, blebbastatin treatment reduced Drp1 recruitment onto mitochondria which was completely rescued by overexpressing ER-RFP-Mito constitutive tether (***Fig 5D, E***). A similar phenotype was also observed in NM2A depleted HeLa cells where ER-RFP-Mito expressing NM2A depleted cells had comparable mitochondrial Drp1 compared to the untransfected ones (***Fig 5D, E***).

**Figure 5:**
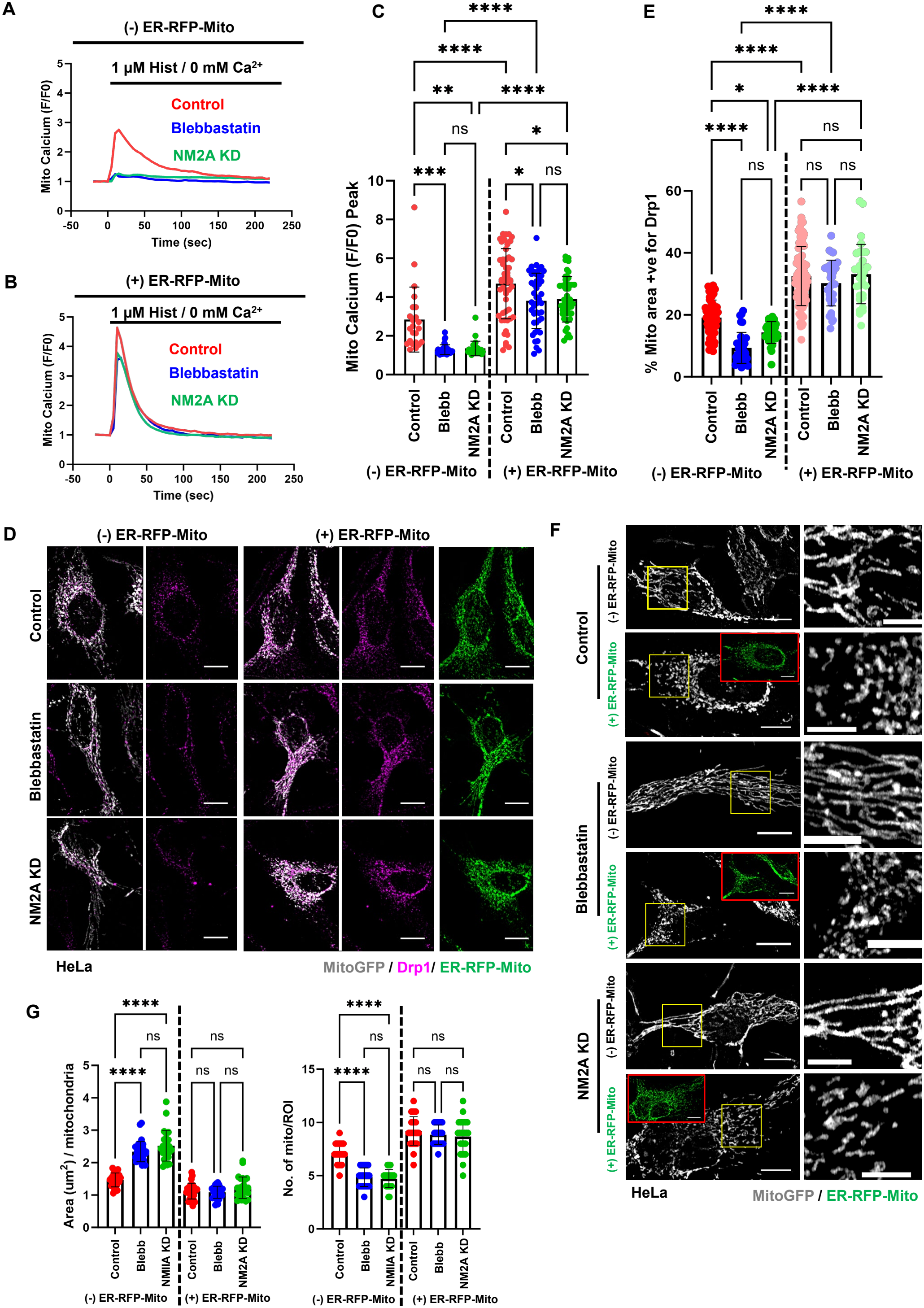
ERMC induction restores mitochondrial division in NM2A depleted cells. A: Mitochondrial calcium transients measured in control, blebbastatin treated and NM2A KD HeLa cells transfected with Mitochondrial calcium sensor MitoGCaMPf6 (Kd 0.2 µM) following 1 uM Histamine stimulation in the absence of extracellular calcium. B: Mitochondrial calcium transients measured in control, blebbastatin treated and NM2A KD HeLa cells expressing ER-RFP-Mito ERMC tether and transfected with Mitochondrial calcium sensor MitoGCaMPf6 (Kd 0.2 µM) following 1 uM Histamine stimulation in the absence of extracellular calcium. C: Quantification of max fold change in mitochondrial calcium (F/F0) following 1 uM histamine stimulation normalized to pre-stimulated in control and Spire1 KD HeLa cells. Data from 24 (Control), 36 (Blebb), 27 (NM2A KD), 52 (Control + ERMT), 44 (Blebb + ERMT) and 42 (NM2A + ERMT) cells from 3 independent experiments. Graph shows mean ± S.D. One-way Anova used. *** p=0.0002 (Ctrl Vs Blebb), ** p=0.0012 (Ctrl Vs NM2A KD), * p=0.0167 (Ctrl + ERMT Vs Blebb + ERMT), * p=0.0437 (Ctrl + ERMT Vs NM2A KD + ERMT), **** p<0.0001 (for all others). D: Representative fixed HeLa cell images (Control, Blebbastatin treated and NM2A KD) expressing mitoGFP with or without ER-RFP-Mito co-expression stained for Drp1 (in magenta). Scale: 10 µm E: Quantification showing % mitochondrial area positive for Drp1 from images shown in 5D. Data from 74 (Control), 36 (Blebb), 29 (NM2A KD), 83 (Control + ERMT), 34 (Blebb + ERMT) and 30 (NM2A KD + ERMT) cells across 3 independent experiments. Graph shows mean ± S.D. One-way Anova used. * p=0.0397 (Ctrl Vs NM2A KD), **** p<0.0001 (for all others). F: Representative fixed HeLa cell images (Control, Blebbastatin treated and NM2A KD) expressing mitoGFP with or without ER-RFP-Mito. Scale: 10 µm G: Quantification of mitochondrial morphology expression as number of mitochondria per ROI (25 µm^2^) and area per mitochondrion from images collected in figure 5F. Data from 25 (Control), 29 (Blebb), 25 (NM2A KD), 30 (Control + ERMT), 27 (Blebb + ERMT) and 25 (NM2A KD + ERMT) cells across 3 independent experiments. Graph shows mean ± S.D. One-way Anova used. **** p<0.0001.

Since expression of constitutive ERMC tether rescued both the mitochondrial calcium uptake and mitochondrial Drp1 recruitment, we asked whether this would also rescue the mitochondrial morphology in NM2A inhibited/depleted cells. Overexpression of ER-RFP-Mito caused mitochondrial fragmentation in control HeLa cells. While acute blebbastatin treatment caused mitochondrial elongation in control cells, ER-RFP-Mito expressing cells retained fragmented mitochondria (***Fig 5F, G***) suggesting that NM2A inhibition was ineffective in causing mitochondrial elongation in cells with tethered ERMC. Further, we first depleted NM2A in HeLa cells for 72 hours which caused significant elongation of mitochondria (***Fig 5F, G***). We then expressed ER-RFP-Mito for 16 hours which fragmented mitochondria both in the control and NM2A depleted cells (***Fig 5F, G***). Cumulatively, these results suggest that NM2 inhibition significantly alters abundance and extent of ERMC and induces defects in mitochondrial division. Re-enforcing ERMC in these cells can significantly restore the events that lead to successful mitochondrial division.

## Discussion

In the present work we have unraveled not only how NM2 mediates mitochondrial division but also postulated a mechanistic basis of INF2-polymerized actin mediated regulation of ERMC. Firstly, we demonstrate that both acute and chronic depletion of NM2 significantly decreases close contacts between ER and Mitochondria. Secondly, generation of INF2 mediated actin assembly functions as a disrupter of ERMC in the absence of NM2. Calcium stimulation recruits NM2A explicitly close to OMM transforming INF2-mediated actin filaments into a linker leading to increase in ERMC. Further we show that INF2 alone generates the requisite anti-parallel actin assembly for NM2 incorporation and does not require contributions from Spire1. Infact, Spire1 is required for mitochondrial recruitment of Drp1 and is dispensable for its role in regulation of INF2-actin-NM2 mediated ERMC. Finally, we show that induction of ERMC using synthetic linker restores mitochondrial division in cells depleted of NM2A.

Actin filaments have been shown to play an important role in mediating ER-Mitochondrial crosstalk. While INF2 polymerized linear actin filaments induces ERMC ^6,10^, it was difficult to explain how a stiff linear actin bundle would facilitate linking the two organelles. Indeed, the actin machinery have been shown to generate force in cellular and organismal context ^28–31^ and more recently Arp2/3 polymerized mitochondrially associated actin filaments were shown to force mitochondrial motility ^29^ and disrupt ERMC ^26^. Our results somewhat explain this paradox. In case of INF2-mediated actin filaments, activation and incorporation of NM2 isoforms into the actin meshwork ^20,22^ close to outer mitochondrial membrane transforms these linear actin filaments from a spacer to a linker promoting ERMC. Infact depletion of NM2 transforms these actin filaments into a steric spacer (similar to the Arp2/3 generated mitochondrially associated actin filaments) which severely disrupts ERMC. This disruption is significantly diminished upon depletion of INF2 or latrunculin A treatment suggesting an active-actin mediated phenomenon. Moreover, the Arp2/3 polymerized mitochondrially associated actin filaments have been shown to be coated with tropomyosin3.1^32^ which might inhibit faithful incorporation of NM2A.

NM2 appears to play multiple role(s) in mediating ER-Mitochondrial crosstalk. While acute and chronic loss of NM2 isoforms (A, B or C) was shown to significantly reduce the extent of INF2-mediated actin assembly in U2OS cells ^20^, similar reduction of actin assembly were not seen in HeLa or MEF cells (Fig 1 and 2). These can either be cell-type differences or the participating INF2 isoforms in these cell types. While U2OS cells predominantly express the cytosolic INF2-noncaax, both HeLa and MEF cells express significant amount of ER bound INF2-caax. Since the ER-bound INF2-caax primarily functions as a regulator of ERMC ^6,10^, it also remains to be seen whether rapid incorporation of NM2 is determined by the spatial organization of the actin meshwork either polymerized in the cytosol by INF2-noncaax or on the ER by INF2-caax.

Another important aspect is to understand the precise localization of NM2 during actin-mediated ERMC. NM2 activation temporally phenocopies INF2-mediated actin assembly following calcium stimulation ^20^. However, activated NM2 has been shown to outlive calcium induced actin filaments which disassemble with 2-5 minutes ^20^. Following activation, NM2 have been shown to incorporate rapidly into the actin meshwork ^20^ at the mitochondrial constriction and division site ^22^. Our results additionally show that this occurs at the vicinity of OMM. Both PLA experiments and immunoprecipitation experiments suggests that NM2A physically interacts with molecules at OMM. While NM2A recruitment on OMM is dependent on both actin filaments and INF2, it remains to be seen whether disassembly of INF2-mediated actin filaments also allows NM2A (still in its active form) to fall off or it interacts specifically with other mitochondrial members like Myo15 ^33^ or Myo19 ^14^ through the Myosin Regulatory Light Chains (MRLCs) ^34^. While not apparent from our current study, we most probably require the contractile function of NM2 considering an enhancement of ERMC and ER to mitochondrial calcium transport ^6,20^. Interestingly, we have recently shown that an INF2-independent, FMNL1 dependent actin filament is required for the final separation of OMM in a Drp1 dependent manner ^7^. It remains to be seen whether the prolonged lifetime of activate NM2A also plays an integral role during this final stages of OMM division.

Actin within the actomyosin bundle possess graded polarity that is important for myosin-induced force generation ^24^. Our results indicate that INF2 generated actin filaments from ER wrapped around a dividing mitochondria ^35^ is enough to generate polarized actin filaments for NM2 incorporation and activity. Interestingly, Spire1 generated actin filaments from OMM seems dispensable for actin-mediated ERMC. This is in stark contrast to previous reports that showed Spire1 coordinates with INF2-mediated actin filaments to regulate ERMC and mitochondrial division ^13,36^. While in these previous studies evaluation of ERMC was based on light microscopy analysis, it is most likely that the resolution limit affected estimation of ERMC. Instead, we use PLA to show that Spire1 depletion has no effect in proximity of ER and Mitochondria and functionally Spire1 depleted cells are not compromised for either calcium-induced generation of INF2-mediated actin filaments or agonist-induced IP3R-mediated ER to mitochondrial calcium transport. The point of similarity though is the fact that depletion of Spire1 caused mitochondrial elongation and a decrease in mitochondrial division events. Our work shows that this is most likely due to inhibition of agonist-induced Drp1 recruitment to mitochondria in the Spire1 depleted cells which needs to be studied further.

In this work we see a greater decrease in IP3R-VDAC proximity in NM2A depleted cells compared to overall ER-Mitochondrial proximity raising the question whether NM2 is required for IP3R cluster assembly or activity. A few evidences seem to warrant this speculation. (1) A direct interaction between IP3R and myosin 2 and a resultant effect on calcium signaling was seen in **C**. *elegans* ^37,38^, (2) a sustained decrease in cytoplasmic Ca^2+^ spike during T-cell activation was seen following specific and non-specific inhibition of NM2 ^39^ and (3) Blebbastatin treatment significantly abrogated release of intracellular calcium by antigen-pulsed APCs but not ionomycin ^40^.While our work showed that INF2-mediated actin filaments play a significant role in IP3R cluster assembly, activity and positioning ^10^, depletion of NM2 does not inhibit agonist-induced IP3R-mediated ER calcium release suggesting that IP3R clustering and activity is independent of actomyosin contraction in HeLa cells.

## Materials and Methods

### Cell culture

Human cervical cancer cells (HeLa), human osteosarcoma cells (U2-OS) and HEK-293 cells were obtained from American Type Culture Collection (ATCC). MEF-WT (JR20), MEF-NMIIA-KO (JR20-NMIIA KO) and MEF-GFP-NMIIA-KI cells are described previously ^23^. U2-OS-GFP-Drp1 KI cells was a gift from Dr. Henry Higgs (Dartmouth Medical School) and described elsewhere (^11,12^. All the cells were grown in regular DMEM (Gibco 11-995-065) supplemented with 10% fetal bovine serum at 37°C with 5% CO2. Cell lines were tested every 3 months for mycoplasma contamination using Universal Mycoplasma detection kit (ATCC, 30-1012K) or MycoAlert Plus Mycoplasma Detection Ki (Lonza, LT07-701).

### Plasmids

ER GCaMP6 150 (Kd= 150 µM) was a kind gift from Timothy Ryan (Weil Cornell Medicine, NYC, NY). Mito GCaMPf6 (Kd=0.2 µM), mCherry-OMP-25 and ER-RFP-Mito (ER-Mito constitutive tether) was a kind gift from Gyorgy Hajnoczky (Thomas Jefferson University, Philadelphia, USA). mito-R-Geco, mitoGFP and eGFP-Tom20 were a kind gift from Henry Higgs (Geisel School of Medicine, Dartmouth).

For all experiments, the following amounts of DNA were transfected per 6-well (individually or combined for co-transfection): 200 ng of mito-GCaMPf6, mCherry OMP25, mito-R-Geco, mitoGFP and eGFP-Tom20.

### Plasmid transfections

Cells were seeded at 4×10^5^ cells per well in a 35 mm dish at ∼16h before transfection. Plasmid transfections were made in OPTI-MEM media (Gibco, 31985062) containing 2.5 µl of Lipofectamine 2000 (Invitrogen, 11668) following the manufacturer’s protocol. After 4-6 h of transfection, cells were trypsinized and re-plated onto glass bottomed dishes (MatTek Corporation, P35G-1.5-14-C) at ∼1×10^5^ cells per well (for live cell imaging) or onto coverslips (25/10 mm) for fixed cell analysis. Cells were imaged or fixed ∼16–24 h after transfection.

### siRNA induced knockdown

Cells were seeded at 1×10^5^ cells per well in a 35 mm dish ∼ 16 h before transfection. 63 pg of siRNA was added to OPTI-MEM (Gibco, 31985062) with 2 µl RNAimax (Invitrogen, 13778100), incubated at RT for 20 minutes and added to cells contained in 1 ml of pre-warmed DMEM media. 72-96 hours later cells were transfected with respective reporter constructs and prepared for live/fixed cell analysis. Following siRNA oligos were used:

INF2: 5’-GGAUCAACCUGGAGAUCAUCCGC-3’ (Custom made from IDTDNA)

NMIIA: 5′-GCCACGCCCAGAAGAACGAGAAUGC-3′ (Custom made from IDTDNA)

Spire1: 5’-GGGGUAAAACUUAAGAAGGUCCAAG-3’ (IDT; hs.Ri.SPIRE1.13.2)

### Drug treatments

To evaluate the agonist-induced ER calcium release and mitochondrial calcium uptake either 100 or 1 uM histamine (H7125; Sigma-Aldrich) was used. Agonist was perfused manually at the fifth frame (∼25 sec) during the imaging and not replaced during the entire protocol (5 min).

To inhibit NMII function, cells were treated with 50 uM Blebbastatin (B0560; Sigma-Aldrich) for 1 hour in complete cell culture media.

To induce INF2-mediated actin assembly, cells were treated with 4 uM Ionomycin (I3909; Sigma-Aldrich) either for 60 seconds or for 5 minutes as mentioned in the figures. To block actin assembly cells were treated simultaneously with 0.5 uM Latrunculin A (L5163; Sigma-Aldrich).

### Immunofluorescence

Cells (transfected or un-transfected) were plated onto coverslips ∼16 h prior to fixation and staining. Cells were then fixed with either 1% Glutaraldehyde (for mitochondrial length evaluation) or pre-warmed 4 % PFA (for all other experiments). In case of Glutaraldehyde fixation, cells were washed with PBS post-fixation and incubated with freshly made Sodium borohydride (1 mg/ml) 15 mins (X3). Cells were then washed with PBS, permeabilized with 0.25% TX-100 (10 minutes). For PFA fixed samples, cells were directly permeabilized with 0.1% Triton X-100 for 1 min and washed with PBS three times. In all conditions cells were blocked with 10% FBS in PBS for ∼60 min. Primary antibody was diluted in 1% FBS/PBS and coverslips were incubated on a drop of antibody solution on parafilm in a wet chamber for 1 h. Cells were then washed 6 times with 1X PBS and incubated with appropriate secondary antibody (prepared in 1% FBS/PBS) for 1 hour. Coverslips were again washed 6 times with 1X PBS and mounted on glass slides using ProLong Gold antifade mounting media (Invitrogen #P36930).

#### Primary antibodies

anti-Myosin IIA (Cell Signaling Technology #49349, used at 1:200)

anti-p-MRLC (Cell Signaling Technology #3671, used at 1:200)

anti-Drp1 (Cell Signaling Technology #8570, used at 1:200)

#### Secondary antibodies

Goat anti-Mouse IgG (H+L) Cross-Adsorbed Secondary Antibody, Alexa Fluor™ 647 (Invitrogen #A21235) used at 1:1000; Goat anti-Rabbit IgG (H+L) Cross-Adsorbed Secondary Antibody, Alexa Fluor™ 488 (Invitrogen #A11008) used at 1:1000

### Proximity Ligation Assay (PLA)

PLA (Duolink™ PLA technology, *In Situ* Starter Kit Mouse/Rabbit, MilliporeSigma, cat# DUO92101) was used to evaluate the proximity between Calnexin-Tom20 and IP3R-VDAC. Briefly, cells were seeded onto 12 mm coverslips for 16 hours and then were fixed with either prewarmed 4% PFA for 20 min at RT (Calnexin-Tom20) or pre-chilled methanol for 10 min at - 20C. Cells were washed with PBS (X 3 times) and for PFA fixed samples permeabilized using 0.1% Triton-X-100 for 1 min. Methanol fixed samples were not permeabilized. The cells were then incubated with Duolink blocking buffer for 1-2 hours and incubated with primary antibodies (diluted in Duolink antibody diluent) for 2 hours at RT. Cells were then washed with 5% BSA (15 min x 3) and incubated with Duolink secondary antibodies for 1 hr at 37C. Cells were then washed with Duolink wash buffer A (5 min x 3) and incubated with Duolink ligase for 30 min at 37C. Cells were further washed with Duolink wash buffer A (2 min x 3) and incubated with Duolink polymerase for 90 min at 37 C. The cells were finally washed with Duolink wash buffer B (10 min x 3) and mounted on glass slides using prolong gold antifade reagent. Images were acquired within 24-48 hours. As outlined in the respective figure(s), the cells either expressed mCherry-OMP25 or stained with either Phalloidin (during blocking; 1:500; Invitrogen R415) or WGA (pre-fixation, 5 minutes in complete cell culture media; Invitrogen W32462).

#### Antibodies used

anti-Calnexin (Proteintech 66903-1-Ig used at 1:400)

and anti-Tom20 (Abcam ab78547, used at 1:400)

anti-IP3R (Santa Cruz Biotechnology sc-377518, used at 1:100)

anti-VDAC1 ( Thermo Scientific MA5-33205, used at 1:400)

### Lysate preparation and Western Blot

To evaluate protein abundance, cells from a 35mm dish were washed with PBS after removing the cell culture media and lysates was prepare using immunoprecipitation buffer (IPB) (IPB: 140 mM KCl, 50 mM Tris-HCl (pH 7.4), 2 mM MgCl_2_) with protease and phosphatase inhibitors containing 1% Triton-X100. Cells were lysed on a rotator for 1 h at 4C, then centrifugated for 15 min at 15000 rpm at 4C to collect the supernatant. To run them on SDS-PAGE, samples were mixed with 2xDB (50mM Tris-HCl, pH 6.8, 2mM EDTA, 20% glycerol, 0.8% SDS, 0.02% Bromophenol Blue, 1M NaCl, 4M urea) and separated in a 4-20% precast gradient gels, transferred to a polyvinylidene fluoride membrane (EMD Millipore, IPFL00010). The membrane was blocked with TBS-T (20 mM Tris-HCl, pH 7.6, 136 mM NaCl, 0.1% Tween20) containing 3% BSA (VWR Life Science, VWRV0332) for 1h, then incubated with primary antibody solution at 4°C overnight or 2 hours at RT. After washing with TBS-T, the membrane was incubated with requisite secondary antibody for 1h at room-temperature and developed on a Chemi-doc system using appropriate reagents.

#### Primary Antibodies used

anti-INF2 antibody (Proteintech, 20466-1-AP, used at 1:1000)

anti-Myosin IIA (Cell Signaling Technology #49349, used at 1:1000)

anti-VAPB (Proteintech 66191-1-Ig, used at 1:1000)

anti-PTPIP51 (Proteintech, 20641-1-AP, used at 1:1000 at RT/ 2hrs)

anti-PERK (Cell Signaling Technology #3192, used at 1:1000)

anti-ATAD3A/B (Proteintech 86461-2-RR, used at 1:2000)

anti-Mfn2 antibody (CST, 9482, used at 1:1000)

anti-IP3R (Santa Cruz Biotechnology sc-377518, used at 1:500)

anti-VDAC ( Thermo Scientific MA5-33205, used at 1:1000)

anti-Spir1 ( Santa Cruz Biotechnology sc-515448, used at 1:500)

anti-β-Actin antibody (CST, #3700S, used at 1:5000; SIGMA, A2228 used at 1:10000)

#### Secondary Antibodies used

anti-Rabbit-HRP antibody (Jackson Immuno Research, 111-035-144, used at 1:10000)

anti-Mouse-HRP (Jackson Immuno Research, 715-035-150, used at 1:5000)

anti-rabbit IgG (H+L) antibody conjugated to IRDye 800CW (LICORBio, 926-32211, used at 1:10000)

anti-Mouse IgG (H+L) antibody conjugated to IRDye 680LT (LICORBio, 926-68020, used at 1:10000)

### Immunoprecipitation using GFP-Trap agarose beads

Briefly, HEK-293 cells (expressing eGFP-Tom20) and MEF-GFP-NMIIA-KI cells were seeded into a 10 cm dish and grown overnight. The next day media was removed, washed with PBS and lysates was prepare using immunoprecipitation buffer (IPB) (IPB: 140 mM KCl, 50 mM Tris-HCl (pH 7.4), 2 mM MgCl_2_) with protease and phosphatase inhibitors containing 1% Triton-X100 and Phalloidin (5 µM). Cells were lysed on a rotator for 1 h at 4C, then centrifugated for 15 min at 15000 rpm at 4C to collect the supernatant. ∼10% of the volume was used for the *Input*, and the rest was added to the conditioned GFP-trap-beads. After 2 h mixing on a rotator at 4C, the beads were collected via centrifugation, washed with IPB (X 3) and reconstituted in sample buffer, heated at 95C for 5min, and evaluated through SDS-PAGE.

#### Following Primary antibodies were used

anti-Myosin IIA (Cell Signaling Technology #49349, used at 1:1000)

anti-β-Actin antibody (CST, #3700S, used at 1:5000; SIGMA, A2228 used at 1:10000)

and anti-Tom20 (Abcam ab78547, used at 1:1000)

anti-PTPIP51 (Proteintech, 20641-1-AP, used at 1:1000 at RT/ 2hrs)

anti-VDAC ( Thermo Scientific MA5-33205, used at 1:1000)

### Microscopy

Live-cell images pertaining to Figures 4E-H and fixed cell images pertaining to Figure S1B, S2D were acquired using a Nikon A1 on a Nikon Ti-E base and equipped with an iXon Ultra 888 EMCCD camera. A solid-state 405 smart diode 100-mW laser, solid-state 488 OPSL smart laser 50-mW laser, solid-state 560 OPSL smart laser 50-mW laser, and solid-state 637 OPSL smart laser 140-mW laser were used (objective: 20X, 1.45 NA CFI Plan Apo; Nikon). Images were acquired using Nikon Elements v5.02 and quantified using Image J.

All other fixed cell images were performed on LSM 880 equipped with 63×/1.4 NA plan Apochromat oil objective using the Airyscan detectors (Carl Zeiss Microscopy). The Airyscan uses a 32-channel array of GaAsP detectors configured as 0.2 airy units per channel to collect data that is subsequently processed using Zen2 software. Cells were imaged with the 405-nm laser and 450/30 filter for BFP, 488 nm and 525/30 for GFP, 561 nm and 595/25 for RFP and 640 nm laser and 650 nm LP for Far-red. Images were quantified using Image J.

### Calcium measurements

Cells expressing either ER or mitochondrial calcium sensors were washed twice with PBS and perfused with 0.25 % BSA ECM buffer, calcium-free (ECM: 121 mM NaCl, 5 mM NaHCO_3_, 10 mM Na-HEPES, 4.6 mM KCl, 1.2 mM KH_2_PO_4_, 1.2 mM MgSO_4_, 10 mM glucose, pH7.4) and transferred to the microscope equipped with a heated (37C) stage-top. Cells were recorded for 25 seconds at 5s/frame, stimulated with agonists and imaged for another 5 minutes at 5s/frame. Images were quantified using ImageJ where values were expressed as fold change F/F0 where F0 is the mean of resting fluorescence intensity before stimulus addition.

### Actin burst

To measure actin burst, cells were seeded onto coverslips and allowed to grow for 16-24 hours. Cells were then stimulated with 4 uM ionomycin for 45 seconds in complete cell culture media, fixed with 4% pre-warmed PFA for 20 min at RT, washed with PBS (X3), permeabilized with 0.1% Triton X-100 for 1 min at RT, washed with PBS (X3) and stained with phalloidin-647/ DAPI for 30 minutes at RT. The cells were then washed with PBS and mounted on slides using Prolong gold and imaged.

### Transmission Electron Microscopy

Cells for TEM analysis were fixed using 2% glutaraldehyde, then with 1% OsO_4_ and stained with 0.5% uranyl acetate, pelleted in 2% agarose (Sigma–Aldrich, Type IX ultralow gelling temperature), dehydrated in a dilution series of acetone/ water, and embedded in Spurr’s resin (Electron Microscopy Sciences). The sections were examined with a JEOL JEM1010 TEM fitted with a side-mounted AMT XR-50 5Mpx CCD camera or an FEI Tecnai 12 TEM fitted with a bottom-mounted AMT XR-111 10.5 Mpx CCD camera. Images were taken with or ×3200–4400 (FEI) direct magnification. Interfaces between ER and mitochondria were analyzed using a custom ImageJ script: https://sites.imagej.net/MitoCare/ as described previously ^26^.

### Image analysis and quantification

Image J (NIH) was used to analyze and process all images

#### Quantification of calcium transients

Cells transfected with the indicated calcium probes as described above were plated on MatTek dishes for live-cell imaging. Cells were imaged using a 20X water objective on a heated stage at a single confocal slice in the medial region, approximately 2 μm above the basal surface, to avoid stress fibers. Mean fluorescence intensity was calculated for each cell using the ImageJ plug-in “Time Series Analyzer V3.” after background subtraction (taken from extra-cellular 2-3 ROI in the field). Fluorescence values for each time point after drug treatment were normalized to the mean baseline fluorescence (first five frames) and plotted as intensity fold change over time in seconds. Average fluorescence intensities for mitochondrial calcium and ER calcium were determined by outlining the respective organelle networks. Data were plotted as intensity–time curves each data point using Microsoft Excel.

#### Quantification of actin burst

Medial section from z-stacked images were selected to clearly indicate the nucleus and the peri-nuclear area. Average intensity from a defined ROI was recorded from both the nuclear and peri-nuclear area avoiding the stress fibers in each cell. The ration of nuclear/perinuclear phalloidin staining was calculated and plotted for each condition.

#### Quantification of Drp1-Mito overlap and NMIIA/p-MRLC-Mito overlap

Z-stacked images (using Airyscan) from respective cells either stained or expressing appropriate markers were assessed using Image J. We thresholded and extracted the co-localized pixels between the two channels using the Colocalization ImageJ plugin with the following parameters: ratio 50% (0–100%); threshold channel 1: 30 (0–255); threshold channel 2: 30 (0–255); display value: 255 (0–255). Overlapping pixels between Drp1 and mitochondria and NMIIA/p-MRLC and mitochondria were normalized to total mitochondrial network.

#### Quantification of mitochondrial length

Evaluation of mitochondrial length was performed as follows: Briefly maximum intensity projections were generated from z-stacks acquired and background subtracted using FIJI (rolling ball 20.0). A 225-µm^2^ area of resolvable mitochondria was selected (one ROI/cell in the spread region of the cell) and analyzed using “Analyze Particle” plugin in FIJI to obtain number of mitochondrial fragments and the area of each fragment per ROI. Graphs were plotted for number of mitochondria/ROI and Area/mitochondria. Lesser mitochondria occupying bigger area was deemed as elongated mitochondria.

#### Quantification of mitochondrial division rate

Mitochondrial division rate was calculated as follows: Suitable ROIs were selected for analysis based on whether individual mitochondria were resolvable and did not leave the focal plane. Files of these ROIs were assembled, coded and scrambled by one investigator, and analyzed for division by a second investigator in a blinded manner as to the treatment condition. The second investigator scanned the ROIs frame by frame manually for division events and determined mitochondrial length within the ROI using ImageJ. The results were presented as number of fission events/min/1000 um^2^ of mitochondria.

#### Quantification of PLA assays

z-projected images were background-subtracted using “rolling ball radius” plugin of Image J with a value of 20.0 and phalloidin (actin) channel was used to get the cellular area. Channel containing the PLA dots were converted to 8-bit and binarized. “Analyze particles” plugin was used to record total number of dots and presented as number of dots per mitochondrial area or cellular area. All images collected were quantified.

### Statistical analysis

All statical analysis and p-values were determined using GraphPad Prism 10. To determine *p*-values, either an unpaired Student’s *t*-test was performed between the two groups of data, comparing full datasets as stated in the Figure legends. To compare across more than two conditions, multiple comparisons (unpaired) and one-way or two-ways ANOVA were performed in GraphPad Prism 10. Data are expressed as Mean±SD.

## Acknowledgements

We thank Tim Ryan (Weill Cornell Medicine) for sharing the ER-GCaMP150 calcium sensor, Gyorgy Hajnoczky (Thomas Jefferson University), Henry Higgs (Geisel School of Medicine at Dartmouth), Frieda Kage (Geisel School of Medicine at Dartmouth) and Roberto Dominguez (University of Pennsylvania) for their critical advice and reagents, and to Traf Merc for his help in bridging the results. We would also like to thank Zuzana Nichtova and Nina Petrova from Mitocare TEM Core facility for their support in TEM studies. This work was supported by NIH R35 GM150811-03 (RC) and Margaret Q. Landenberger Research Foundation grant (RC)

## Author Contribution

**Amrapali Ghosh**: Investigation, Methodology, Data curation, Formal analysis, Writing, Review & editing.

**Brandon Tabori**: Investigation, Methodology, Data curation, Formal analysis

**Maite R Zavala**: Investigation, Methodology, Data curation, Formal analysis

**Jordan R Beach**: Methodology, Writing – review & editing.

**Rajarshi Chakrabarti**: Conceptualization, Methodology, Formal analysis, Supervision, Funding acquisition, Project administration, Writing – original draft, Writing – review & editing.

## Supplementary Images

**Figure S1:**
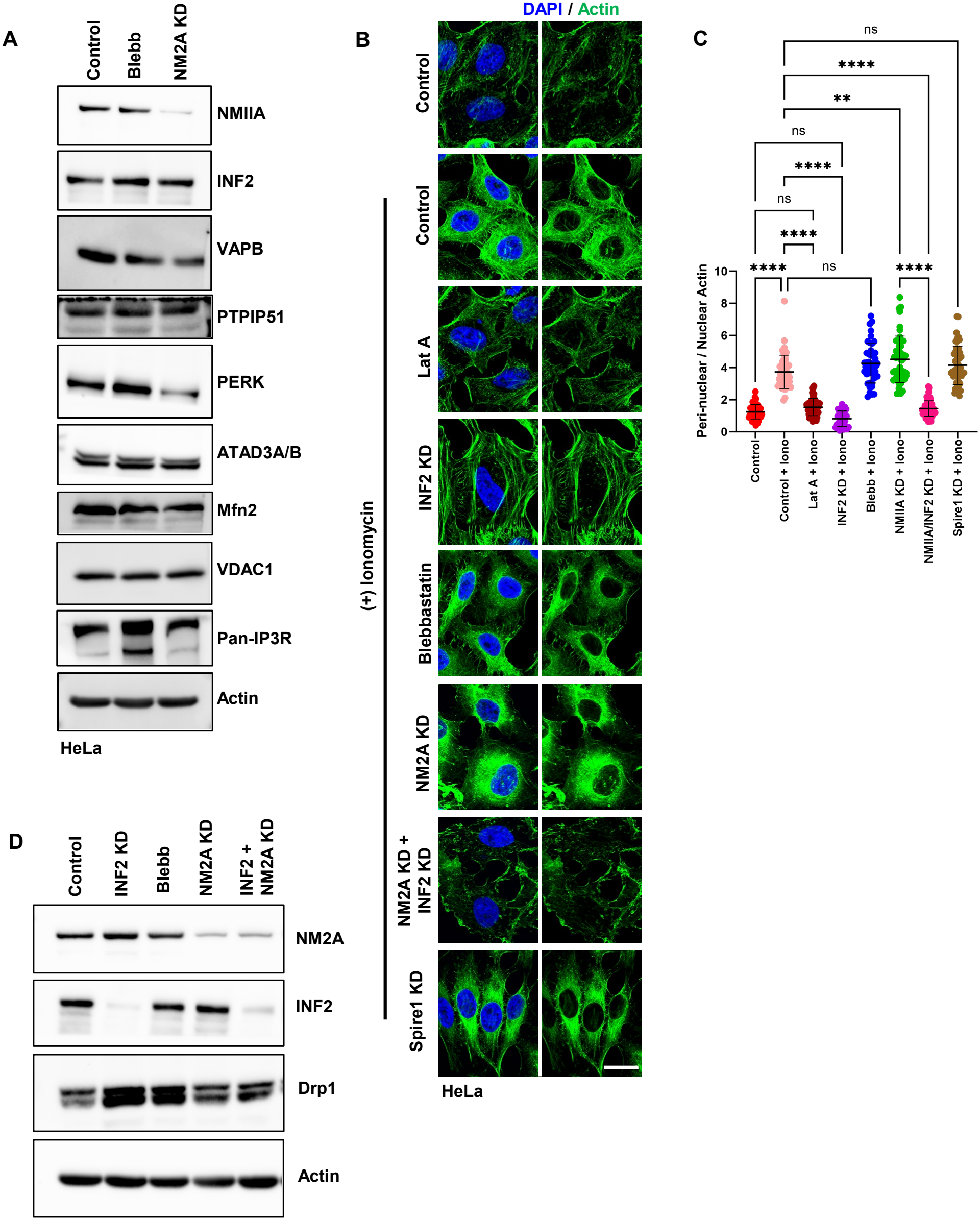
NM2A regulates ERMC in HeLa cells. A: Western blot analysis of Control, Blebbastatin treated and NM2A KD HeLa cells evaluating various ER-Mitochondrial contact proteins. β-Actin used as loading control. B: Representative fixed cell images showing Actin (Rhodamine-phalloidin) and DAPI (nucleus) upon various KDs following ionomycin treatment. Scale: 20 µm C: Quantification of ratio of peri-nuclear/nuclear actin filaments from images shown in Fig S1B. Data from 45 (Control), 51 (Control + Iono), 50 (Control + LatA/Iono), 41 (INF2 KD +Iono), 45 (Blebb + Iono), 48 (NM2A KD + Iono), 54 (NM2A/INF2 KD + Iono) and 56 (Spire1 KD + Iono) cells across 3 independent experiments. Graph shows mean ± S.D. One-way Anova used. ** p=0.0011 (Ctrl Iono Vs. NM2A KD Iono), **** P<0.0001 (all others). D: Western blot analysis of Control, INF2 KD, Blebbastatin treated, NM2A KD and NM2A + INF2 KD HeLa cells evaluating for the respective proteins. β-Actin used as loading control.

**Figure S2:**
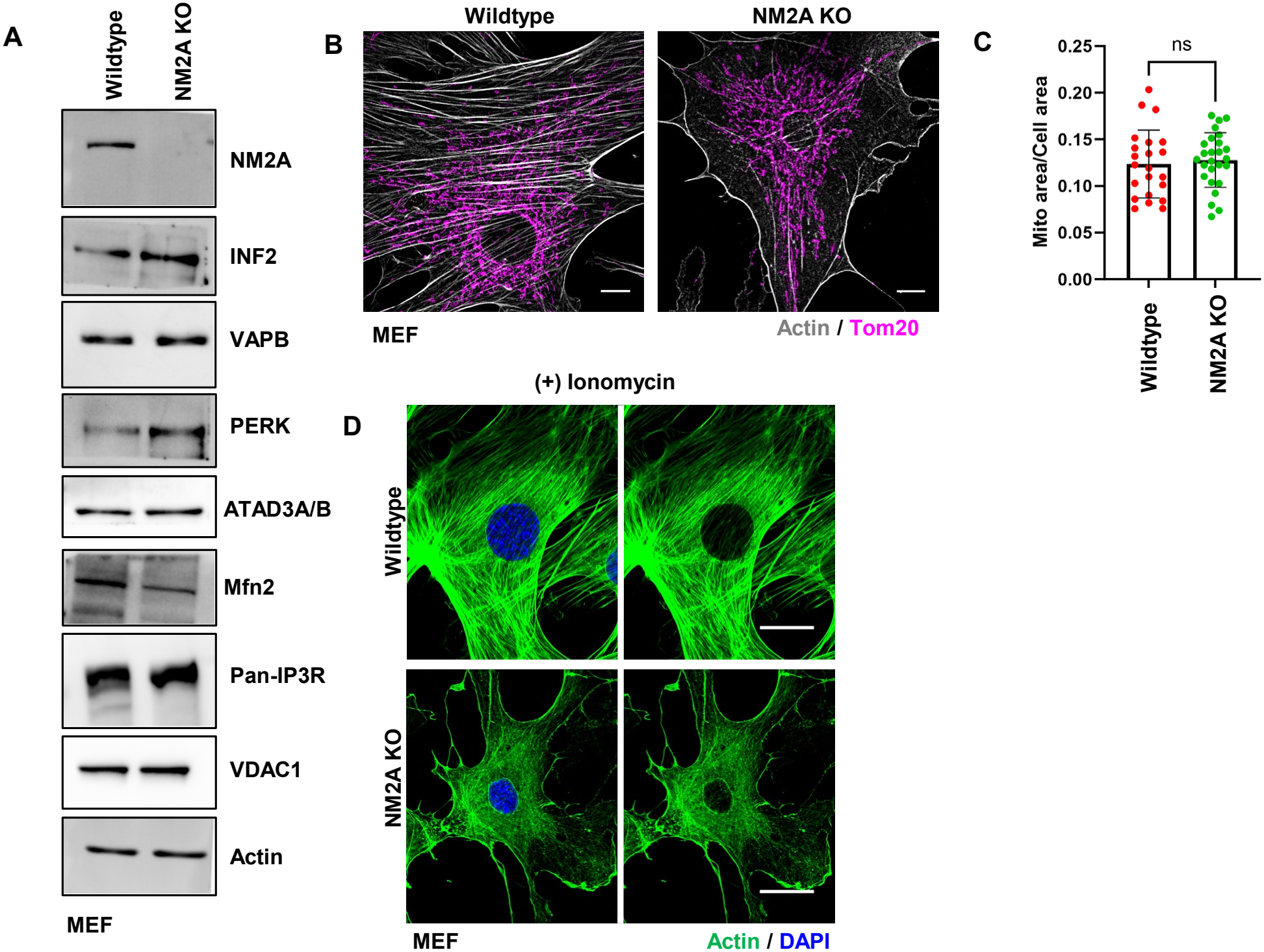
NM2A regulates ERMC in MEF cells. A: Western blot analysis of WT and NM2A KO MEF cells evaluating various ER-Mitochondrial contact proteins. β-Actin used as loading control. B: Representative fixed cell images stained with Rhodamine-phalloidin (Actin; gray) and anti-Tom20 (mitochondria; magenta). Scale: 10µm. C: Quantification of total cellular to mitochondria area from images shown in Fig S2B. Data from 22 (WT) and 26 (NM2A KO) cells across 2 independent experiments. Graph shows mean ± S.D. One-way Anova used. D: Representative fixed cell images showing Actin (Rhodamine-phalloidin; green) and DAPI (nucleus; blue) in WT and NM2A KO cells following ionomycin treatment showing peri-nuclear accumulation of actin filaments Scale: 10 µm

**Figure S3:**
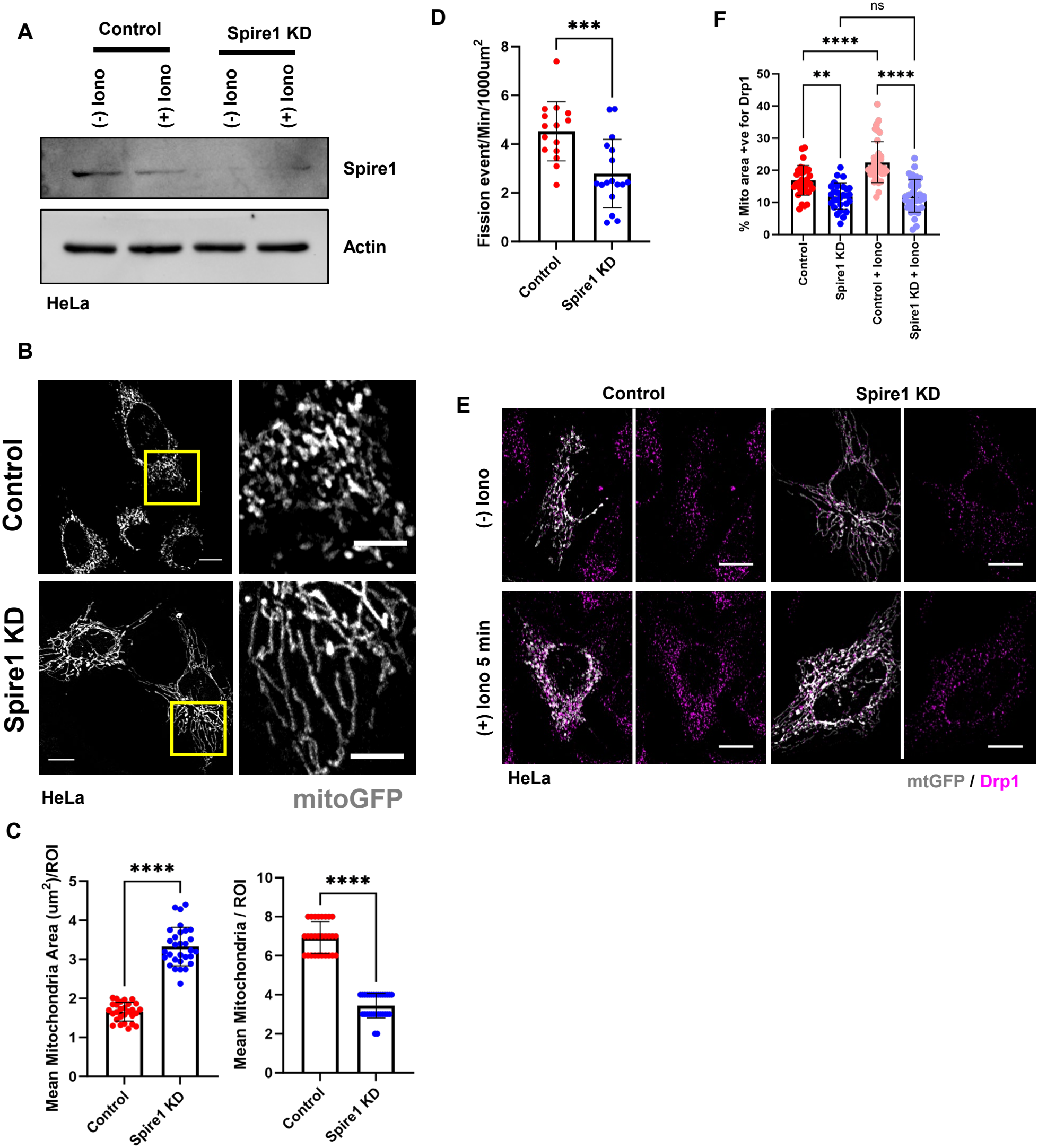
Spire1 KD causes mitochondrial elongation. A: Western blot analysis of WT and Spire1 KD HeLa cells before and after ionomycin treatment evaluating the respective proteins. β-Actin used as loading control. B: Representative fixed cell images showing mitochondria (mitoGFP; gray) in WT and Spire1 KD HeLa cells. Scale: 10 µm (main), 5µm (inset). C: Quantification of mitochondrial morphology expressed as number of mitochondria per ROI (25 µm^2^) and area per mitochondrion from images collected in figure S3. Data from 28 (Control) and 30 (Spire1 KD) cells across 2 independent experiments. Graph shows mean ± S.D. Unpaired t-test used. **** p<0.0001. D: Quantification od mitochondrial fission rates from control and Spire1 KD HeLa cells transfected with mCherry OMP25 expressed as number of fission events/min/1000µm^2^ mitochondrial area. Data from 15 (Control) and 17 (Spire1 KD) cells across 2 independent experiments. Unpaired t-test used. ***p=0.0008 E: Representative fixed HeLa cell (Control and Spire 1 KD) images expressing mitoGFP (gray) and stained for Drp1 (magenta) with or without ionomycin (4 µM/ 5 min) treatment. Scale bar 10 µm. F: Quantification showing % mitochondrial area positive for Drp1 from images shown in 4I. Data from 36 (control), 28 (Spire 1 KD), 37 (Control + Iono) and 35 (Spire 1 KD + Iono) cells from 3 independent experiments. Graph shows mean ± S.D. One-way Anova used. ** p=0.0012 (Control Vs Spire1 KD), **** p<0.0001 (for all others).

